# First molecular detection and genetic characterization of RFAV (Amdoparvovirus carnivoran3) in a domestic dog in Russia

**DOI:** 10.64898/2026.12.15.774328

**Authors:** Andrey Komissarov, Sofia Bragina, Nikita Yolshin, Andrey Ksenafontov, Alexander Perederiy, Anastasia Icheva, Kira Kudrya, Anna Ivanova, Margarita Korzhanova, Daria Danilenko

## Abstract

Raccoon dog and fox amdoparvovirus (RFAV), a member of the species *Amdoparvovirus carnivoran3*, has recently emerged as a potential pathogen of domestic dogs, with two epidemiologically linked cases reported in Serbia and Croatia. Here, we report the first molecular detection and genomic characterization of RFAV in a domestic dog in Russia. Viral DNA was detected in a 20-month-old male Doberman Pinscher presenting with enteropathy, hepatopathy, progressive hypergammaglobulinemia, uveitis, and a perianal abscess. A newly developed whole-genome amplification assay enabled the recovery of a near-complete RFAV genome directly from the clinical specimen. Whole-genome phylogenetic analysis revealed a close relationship between the Russian and Serbian RFAV strains. In the VP2-based phylogeny, all three dog-associated RFAV sequences formed a distinct, strongly supported clade (bootstrap support, 99%). Comparative genomic analysis identified distinctive nucleotide substitutions at the NS1 splice donor and NS3 splice acceptor sites, as well as several amino acid substitutions in the NS1 and VP2 proteins, including substitutions within two antigenic loops of VP2. The functional significance of these genetic differences remains to be established. Our findings expand the known geographical distribution of RFAV infections in domestic dogs and suggest a common evolutionary origin of the dog-associated viruses. However, the limited availability of genomic and epidemiological data precludes definitive conclusions regarding their geographical origin and transmission routes. These findings underscore the importance of integrated genomic surveillance of RFAV in domestic and wild carnivores within the One Health framework to elucidate its evolutionary dynamics, cross-species transmission, and potential impact on canine health.

## Introduction

Parvoviral infections remain a major concern in canine and feline health. Parvoviruses have extensive yet largely understudied wildlife reservoirs and exhibit considerable potential for cross-species transmission. In the late 1970s, a series of mutations altering the host specificity of a feline panleukopenia virus (FPLV)-like ancestor led to the emergence of canine parvovirus type 2 (CPV-2), which rapidly spread worldwide, causing a panzootic in dogs(Parrish and Kawaoka 2005). The first reported detection of canine parvoviruses in human patients with febrile illness in India in 2022 (Yamaguchi et al. 2025) further underscored the importance of including parvoviruses in systematic genomic surveillance efforts within the One Health framework.

Members of the genus *Amdoparvovirus* (family *Parvoviridae*) are small, single-stranded DNA viruses historically associated primarily with carnivores. The best-characterized member of the genus is Aleutian mink disease virus (AMDV), assigned to the species *Amdoparvovirus carnivoran1*, whose genome organization and molecular mechanisms of replication have been extensively investigated (Huang et al. 2014). For most other amdoparvoviruses, however, these characteristics have largely been inferred from comparative genomic and phylogenetic analyses(Canuti et al. 2022). Recent discoveries of amdoparvoviruses in rodents, bats, and shrews, together with the identification of endogenous amdoparvoviral elements in rodent genomes, suggest a considerably broader host range and a more ancient evolutionary history than previously recognized (Briggs et al. 2026; Pénzes et al. 2018; Canuti et al. 2015, 2022; Kamani et al. 2022; Jackson et al. 2026).

Of particular interest in the context of canine health is raccoon dog and fox amdoparvovirus (RFAV), assigned to the species *Amdoparvovirus carnivoran3*. RFAV was first isolated from clinically affected farmed raccoon dogs (*Nyctereutes procyonoides*) and Arctic foxes (*Vulpes lagopus*) in China and was shown to occupy an intermediate phylogenetic position between AMDV and gray fox amdovirus (Shao et al. 2014). Subsequent reports of RFAV infection in mink and badgers (Høeg et al. 2025) and, more recently, in domestic dogs have further expanded its known host range and raised questions regarding its transmission dynamics, host specificity, and pathogenic potential across carnivore species.

The first documented case of RFAV infection in a domestic dog was reported in 2026 in Novi Sad, Serbia, in a Doberman Pinscher imported from Russia (Gajdov et al. 2026). Subsequently, an epidemiologically linked case was identified in another Doberman Pinscher in Croatia (Ćorić et al. 2026). The occurrence of epidemiologically linked infections in dogs of the same breed in two European countries raised questions regarding the geographical origin of the virus, its potential circulation within canine breeding populations, and the role of international dog movement in its dissemination. The Russian origin of the index case in Serbia further highlighted the need to investigate the circulation of RFAV among domestic dogs in Russia.

Here, we report the first molecular detection and genetic characterization of RFAV in a domestic dog in Russia and describe the clinical and laboratory findings associated with the infection.

## Materials and Methods

### Clinical findings and sample collection

In August 2026, specimens were collected from seven dogs in the Moscow Region, Russia (Table 1). The specimens were initially tested at the Poisk Veterinary Laboratory and subsequently referred to the Smorodintsev Research Institute of Influenza for further molecular investigations.

**Table 1.**
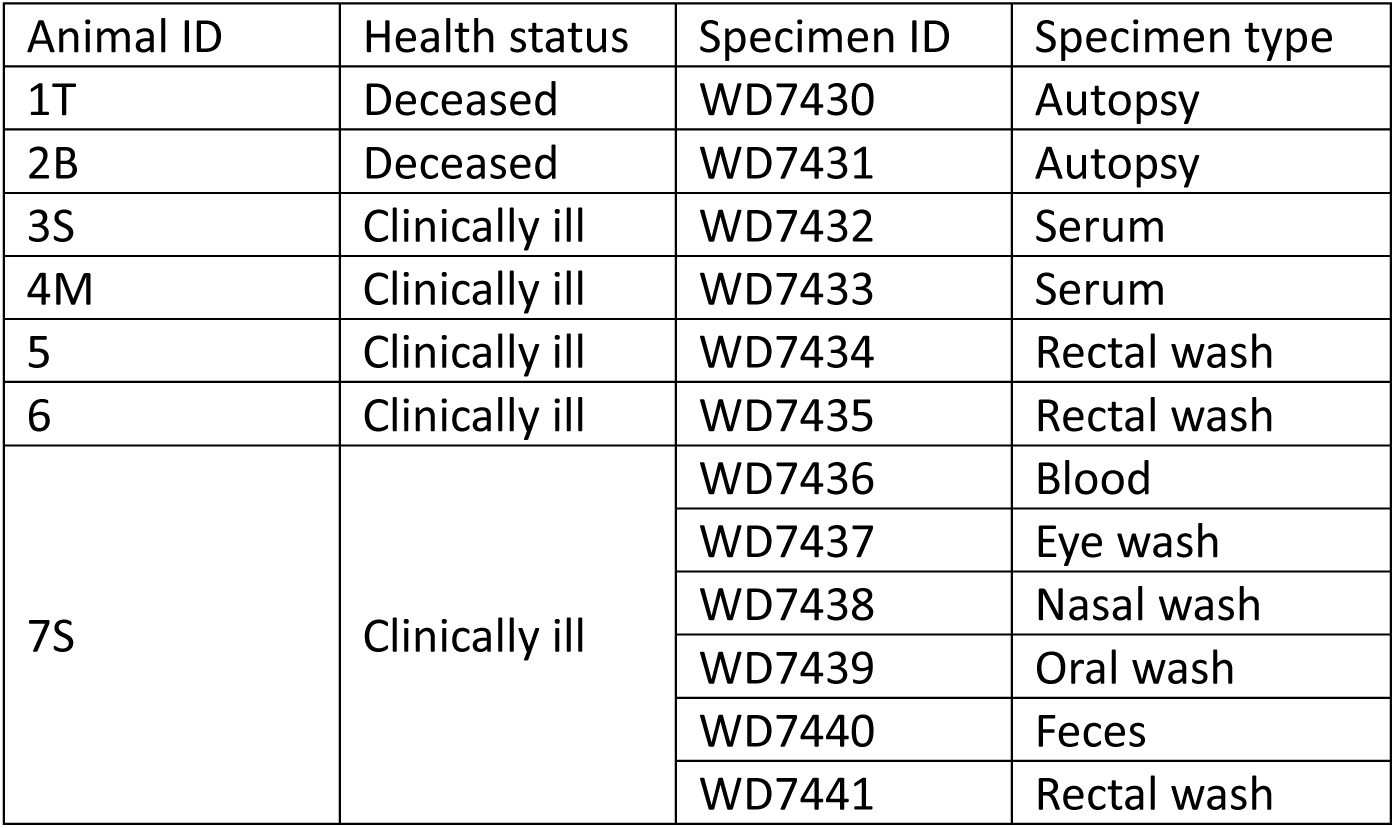
Characteristics of the dogs included in the study and types of specimens collected.

| Animal ID | Health status | Specimen ID | Specimen type |
|---|---|---|---|
| 1T | Deceased | WD7430 | Autopsy |
| 2B | Deceased | WD7431 | Autopsy |
| 3S | Clinically ill | WD7432 | Serum |
| 4M | Clinically ill | WD7433 | Serum |
| 5 | Clinically ill | WD7434 | Rectal wash |
| 6 | Clinically ill | WD7435 | Rectal wash |
| 7S | Clinically ill | WD7436 | Blood |
|  |  | WD7437 | Eye wash |
|  |  | WD7438 | Nasal wash |
|  |  | WD7439 | Oral wash |
|  |  | WD7440 | Feces |
|  |  | WD7441 | Rectal wash |

A 20-month-old male Doberman Pinscher (animal ID: 3S) from Doberman Pinscher breeding kennel in Moscow region developed clinical signs in November 2025. The clinical presentation (See Supplementary Figure 1) included acute enteropathy, signs of hepatopathy, progressive hyperglobulinemia, uveitis, and a perianal abscess. Serum biochemical analysis revealed marked hypergammaglobulinemia (48.0 g/L) and a reduced albumin-to-globulin (A/G) ratio (0.45). Real-time PCR testing yielded negative results for Aleutian mink disease virus (AMDV), canine adenovirus (CAdV), canine parvovirus type 2 (CPV-2), canine distemper virus (CDV), Brucella spp., and Leptospira spp. Serum samples were collected ante mortem for further laboratory investigations.

### RFAV detection and sequencing

DNA was extracted from canine specimens using the FAST-R kit (Nextbio, Russia) on an AutoPure96 automated nucleic acid extraction system (Allsheng, China). A fragment of the RFAV VP2 gene was amplified by PCR using the AV7-F/AV7-R primer pair previously described by Shao et al. (Shao et al. 2014). Each 25-µL reaction mixture contained 12.5 µL of 2× BioMaster LR-HS PCR Master Mix (Biolabmix, Russia), 0.5 µL of each primer (AV7-F: 5ʹ-CCA ACA AGT AAT GAC ACC TTG GT-3ʹ and AV7-R: 5ʹ-CCT GCT GGT ATT ATC CAT TCA GGA-3ʹ) at a working concentration of 10 pmol/µL, 5 µL of template DNA, and molecular biology-grade water to a final volume of 25 µL. Amplification was performed on a CFX96 thermal cycler (Bio-Rad, USA) under the following cycling conditions: initial denaturation at 94 °C for 3 min, followed by 40 cycles of denaturation at 94 °C for 10 s, annealing at 53 °C for 30 s, and extension at 68 °C for 90 s, with a final extension at 68 °C for 5 min. PCR products were analyzed by electrophoresis on a 1.7% agarose gel and subsequently subjected to next-generation sequencing (NGS) library preparation.

For whole-genome amplification, each 25-µL reaction mixture contained 12.5 µL of 2× BioMaster LR-HS PCR Master Mix (Biolabmix, Russia), 1 µL of the pooled primer solution at a working concentration of 10 pmol/µL (see the Results section for primer sequences), 0.25 µL of SYBR Green dye solution, 5 µL of template DNA, and molecular biology-grade water to a final volume of 25 µL. The thermal cycling profile consisted of initial denaturation at 94 °C for 4 min, followed by 50 cycles of denaturation at 94 °C for 15 s, annealing at 57 °C for 45 s, and extension at 68 °C for 4 min 30 sec, with a final extension at 68 °C for 15 min. Amplification success was assessed by melting curve analysis. Two separate amplification reactions were performed for each specimen. Only specimens for which both reactions yielded amplification products with melting temperatures (*T*ₘ) above 78 °C were selected for sequencing.

Amplicon libraries were prepared using the Illumina DNA Prep Kit (Illumina, USA) according to the manufacturer’s instructions. 2 × 150-bp paired-end sequencing was performed on an Illumina NextSeq 2000 platform (Illumina, USA).

### Data analysis

The quality of raw sequencing reads was assessed using FastQC v0.12.1 (Andrews 2010). Low-quality reads and adapter sequences were removed using fastp v0.23.4 (Chen et al. 2018), and overlapping paired-end reads were merged using PEAR v0.9.6 (Zhang et al. 2014).

The processed reads were mapped to the RFAV reference genome (GenBank accession no. NC_025825.1) using BWA-MEM2 v2.2.1 (Vasimuddin et al. 2019). Read distribution and sequencing depth across the reference genome were assessed using SAMtools (Danecek et al. 2021), and a reference-based consensus sequence was generated using iVar v1.4.3 (Grubaugh et al. 2019). In parallel, *de novo* assembly was performed using MEGAHIT v1.2.9 (Li et al. 2015). The resulting contigs were compared with the reference-based consensus sequence to identify and resolve discrepancies. Sequencing depth profiles were visualized using the Python library Matplotlib v3.10.8 (Hunter 2007).

Complete genome sequences of amdoparvoviruses were retrieved from GenBank. The full list of sequences included in the analysis is provided in Supplementary Table S1. Multiple sequence alignment was performed using MAFFT v7.526, followed by alignment cleaning using Goalign v0.4.1 (Lemoine and Gascuel 2021). A maximum-likelihood phylogenetic tree was inferred from the cleaned alignment using RAxML-NG v2.0.4 (Kozlov et al. 2019). Branch support was assessed using 1,000 standard nonparametric bootstrap replicates and expressed as Felsenstein bootstrap proportions (FBP). The resulting phylogeny was visualized and annotated in R v4.6.2 using the ggtree package v4.4.0 (Yu 2020). Animal silhouettes for visualizations were obtained from PhyloPic.org (Keesey, n.d.). Recombination analysis was performed using RDP v5.64 (Martin et al. 2021).

Sequence logos were generated using a custom Python script (Python v3.12.16) and the Matplotlib library v3.10.8, following the approach described by Schneider and Stephens (Schneider and Stephens 1990). Nucleotide frequencies at each alignment position were calculated independently for each sequence subset, excluding gaps and ambiguous nucleotide characters. All sequences were assigned equal weights. For subsets represented by a single sequence, the corresponding sequence logos reflect the observed nucleotide composition and should not be interpreted as evidence of intraspecific conservation.

Haplotype relationships among partial VP2 nucleotide sequences were visualized using a minimum spanning network constructed in PopART (Leigh and Bryant 2015), with the epsilon parameter (ε) set to 0 to retain only minimum-length connections, including equally parsimonious alternatives. Alignment positions containing gaps were excluded from the analysis. The VP2 fragment (2754-3525 nt) was selected because it was the only genomic region for which sequence data were available for all RFAV isolates from domestic dogs at the time of the analysis.

## Results

### RFAV identification

All specimens from dogs with suspected RFAV infection were screened by conventional PCR targeting a fragment of the VP2 gene (Shao et al. 2014). Only one specimen (WD7432) yielded an amplicon of the expected size, as determined by agarose gel electrophoresis (Fig. 1).

**Fig. 1.**
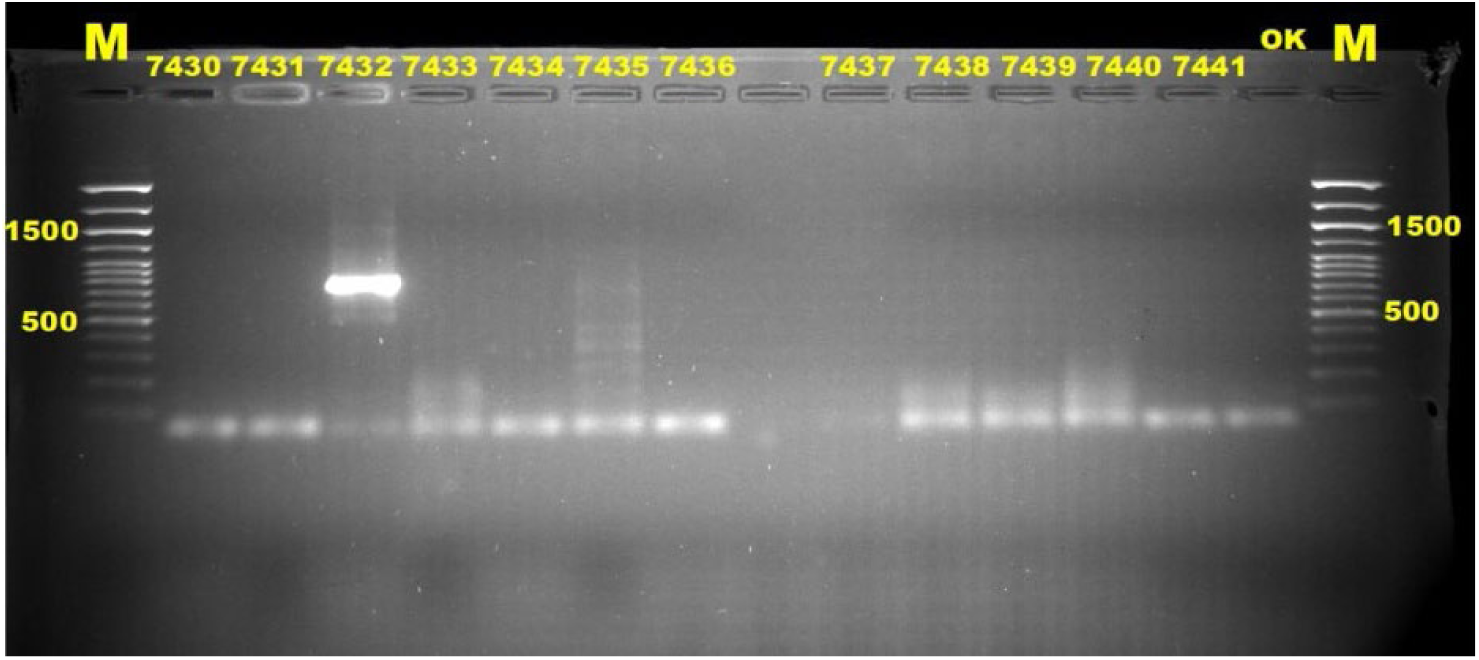
Detection of RFAV DNA in canine specimens by PCR. PCR products were analyzed by electrophoresis on a 1.7% agarose gel. Lanes 7430–7441 correspond to specimens WD7430–WD7441; M - DNA size marker; OK - negative control.

Sequencing of the PCR amplicon obtained from specimen WD7432 yielded approximately 100,000 reads that mapped to the RFAV reference genome. The resulting VP2 fragment exhibited 99.74% nucleotide sequence identity with both RFAV sequences obtained from domestic dogs in Serbia (strain NIVNS01_RFAV, GenBank accession no. PZ348355.1) and Croatia (strain V-195-26, GenBank accession no. QB046874.1) and 98.47% nucleotide sequence identity with strain HeB-MO1 (GenBank accession no. OM451166.1), identified in a raccoon dog in China. Based on these findings, specimen WD7432 was confirmed to be RFAV-positive and selected for whole-genome sequencing.

### Development of whole-genome amplification assay

Nucleotide sequences of raccoon dog amdoparvovirus and Arctic fox amdoparvovirus available in GenBank were retrieved and subjected to multiple sequence alignment. A consensus sequence was generated from the resulting alignment and used as a template for the design of oligonucleotide primers for whole-genome amplification using a tiling approach. The predicted melting temperatures (Tₘ) of the primers ranged from 60 to 62 °C, and the expected amplicon sizes ranged from 922 to 1,455 bp. The primer sequences are provided in Table 2, and the amplicon tiling scheme spanning the RFAV genome is shown in Fig. 2.

**Fig. 2.**
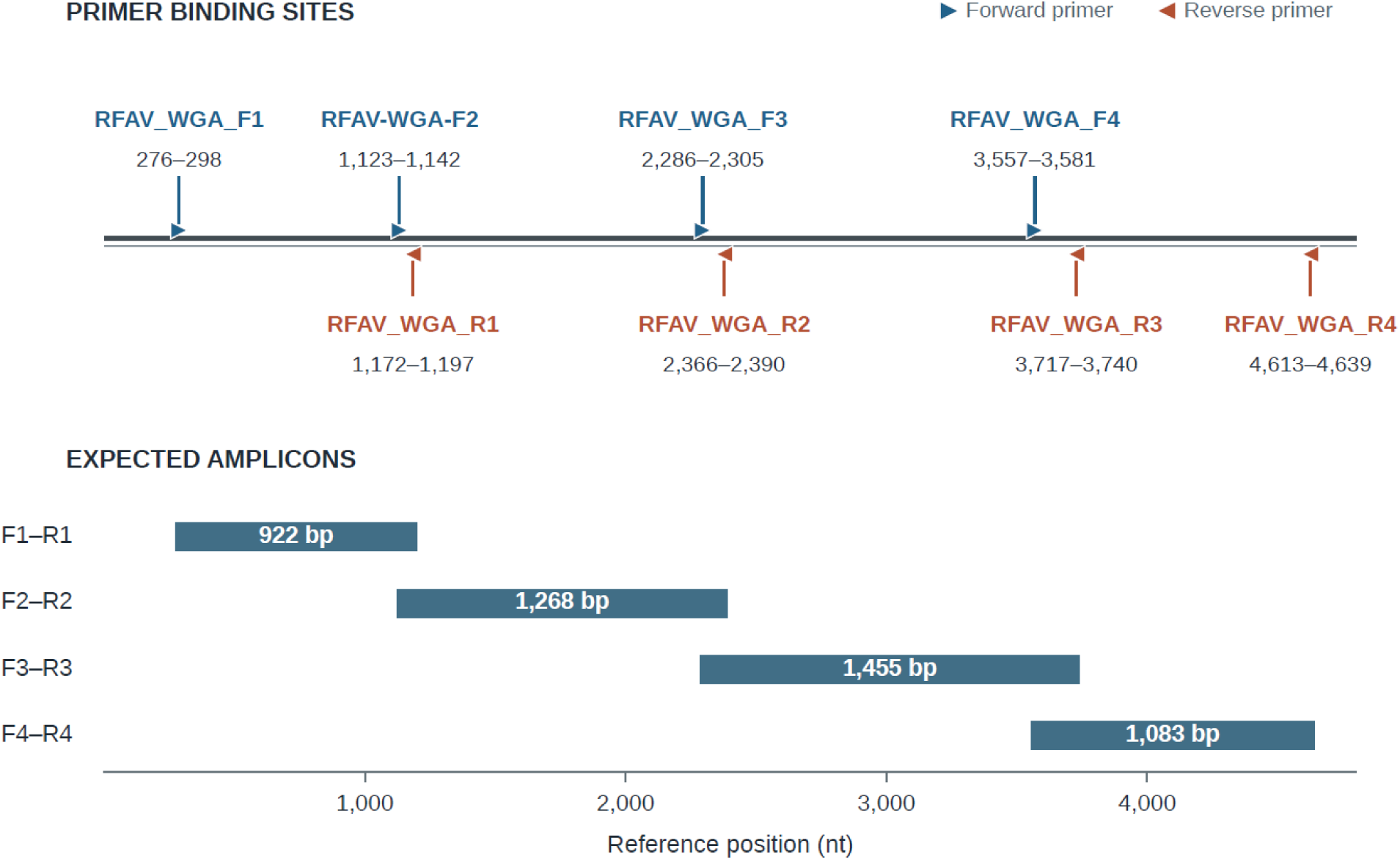
Schematic representation of the amplicon tiling strategy for whole-genome amplification of RFAV.

**Table 2.**
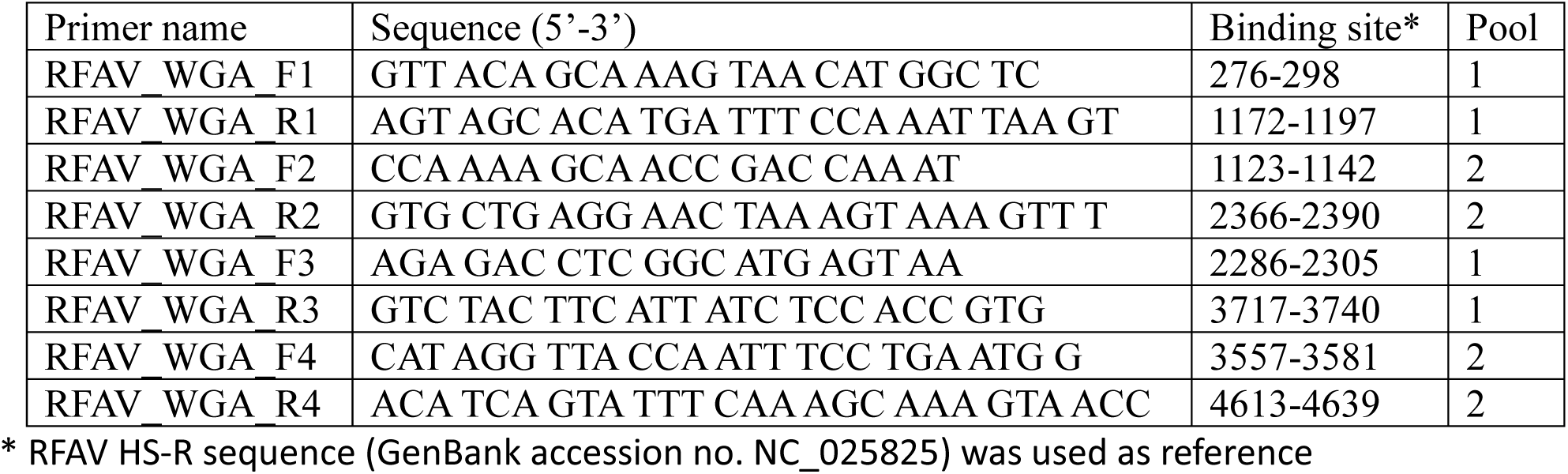
Oligonucleotides for RFAV whole-genome amplification.

Portions of the 5ʹ- and 3ʹ-terminal non-coding regions of the RFAV genome were amplified using the additional primers RFAV_WGA_ITR-5 (5ʹ-TTGTGTAACTGCTCTGTGCTT-3ʹ) and RFAV_WGA_ITR-3 (5ʹ-CTGATGTAGGAATACAAAATACTAACAT-3ʹ), respectively. RFAV_WGA_ITR-5 was paired with RFAV_WGA_R1, and RFAV_WGA_ITR-3 was paired with RFAV_WGA_F4.

### RFAV whole-genome sequencing

A total of 1.2 M sequencing reads was obtained from the amplicons generated from specimen WD7432. *De novo* assembly using MEGAHIT v1.2.9 yielded three overlapping contigs of 2,144, 1,719, and 1,218 nucleotides in length. The resulting contigs were compared with the reference-based consensus sequence and used to resolve discrepancies.

A near-complete genome of RFAV/Russia/MOW-WD7432/2026 was successfully recovered from the clinical specimen. The newly developed whole-genome amplification assay provided high and relatively uniform sequencing depth across the recovered portion of the RFAV genome (Fig. 3). The only region that remained unresolved was the 3ʹ-terminal non-coding region, corresponding approximately to nucleotide positions 4,715–4,928 of the reference genome (GenBank accession no. NC_025825.1).

**Fig. 3.**
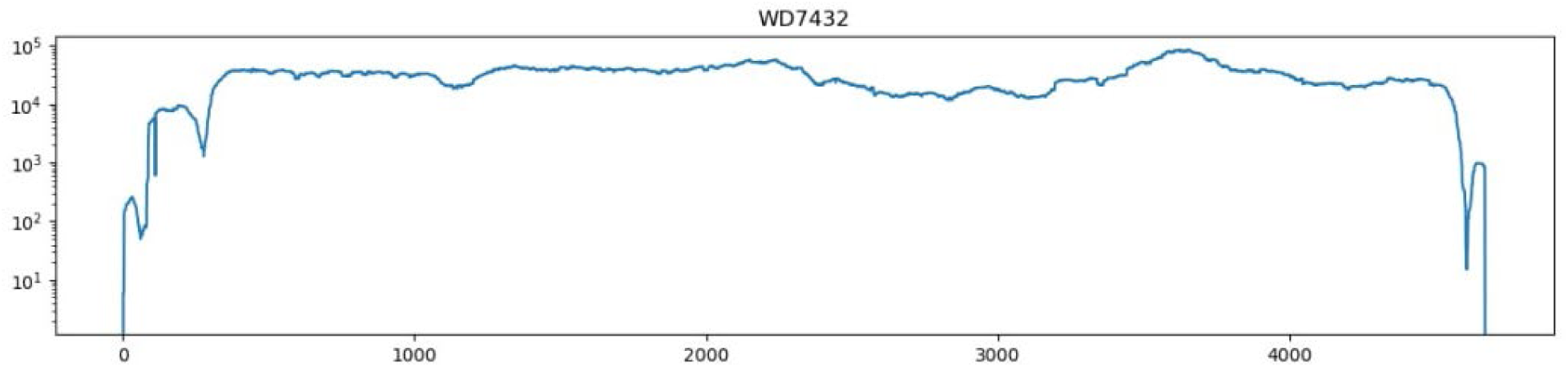
Sequencing depth across the RFAV reference genome for specimen WD7432.

The near-complete genome sequence of RFAV/Russia/MOW-WD7432/2026 was compared with all publicly available complete genome sequences of Amdoparvovirus carnivoran3 retrieved from GenBank. The most closely related sequences were those of strain NIVNS01_RFAV (GenBank accession no. PZ348355) from a domestic dog in Serbia and strains HS-R (NC_025825) and SJZ (PV580269) from raccoon dogs in China. Pairwise nucleotide sequence identities were calculated at the whole-genome level and separately for the two major open reading frames (ORFs) encoding NS1 and VP1 (Table 3).

**Table 3.** Pairwise nucleotide sequence identities between RFAV/Russia/MOW-WD7432/2026 and other members of the species Amdoparvovirus carnivoran3 based on whole-genome sequences and spliced NS1 and VP1 coding sequences.

| Strain | GenBank Acc.No | Sequence identity, % |  |  |
|  |  | Whole genome | NS1 | VP1 |
|---|---|---|---|---|
| HS-R | NC_025825 | 97,56 | 97,19 | 97,30 |
| SJZ | PV580269 | 97,66 | 96,72 | 98,14 |
| NIVNS01_RFAV | PZ348355 | 99,23 | 99,69 | 99,71 |

### Phylogenetic analysis and haplotype network reconstruction

Phylogenetic relationships between the newly sequenced RFAV/Russia/MOW-WD7432/2026 and other amdoparvoviruses were inferred based on whole-genome sequences and individual NS1 and VP2 coding sequences. Whole-genome phylogenetic analysis placed RFAV/Russia/MOW-WD7432/2026 within the Amdoparvovirus carnivoran3 clade, where it clustered closely with the RFAV sequence obtained from a domestic dog in Serbia (GenBank accession no. PZ348355) (Fig. 4).

**Fig. 4.**
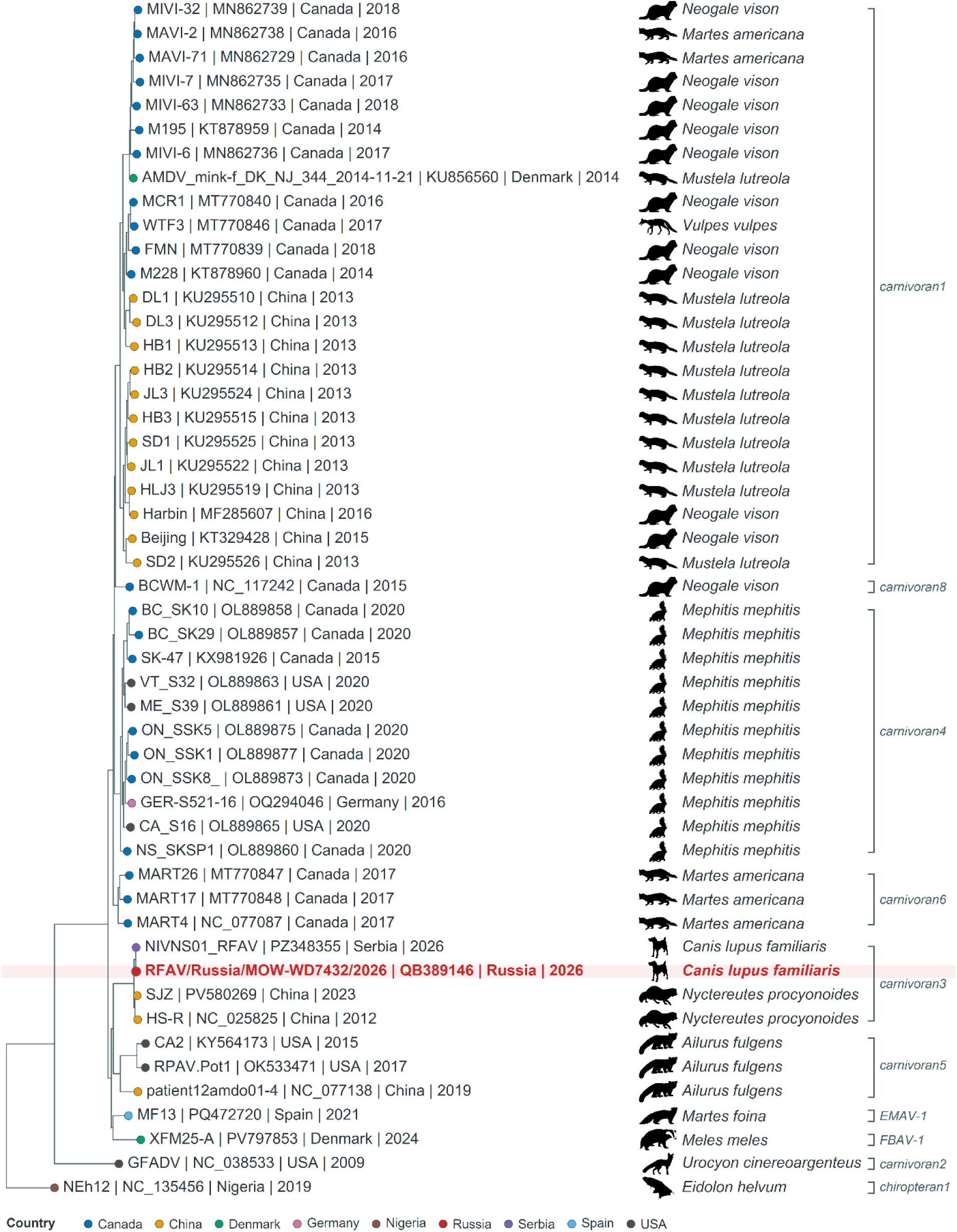
Maximum-likelihood phylogenetic tree based on whole-genome nucleotide sequences of amdoparvoviruses. Bat amdoparvovirus NEh12 was used as the outgroup. The sequence generated in this study (RFAV/Russia/MOW-WD7432/2026) is highlighted in red. Animal silhouettes were obtained from PhyloPic (https://www.phylopic.org/).

Phylogenetic analyses based on the NS1 and VP2 coding sequences corroborated the placement of RFAV/Russia/MOW-WD7432/2026 within the Amdoparvovirus carnivoran3 clade. The inclusion of partial RFAV sequences available in GenBank provided additional phylogenetic context, particularly through the inclusion of strain V-195-26 from Croatia (GenBank accession no. QB046874.1), representing the second genetically characterized case of RFAV infection in a domestic dog.

In the VP2-based phylogenetic tree, RFAV sequences obtained from domestic dogs in Russia, Serbia, and Croatia formed a distinct, well-supported clade (bootstrap support, 99%). Within this clade, the Serbian and Croatian sequences clustered together (bootstrap support, 92%). The Russian and Serbian RFAV sequences were also closely related in the NS1-based phylogenetic tree. However, the overall tree topology differed between the two genomic regions, and RFAV sequences of canine origin did not form a distinct monophyletic group in the NS1-based phylogeny (Fig. 5A, B).

**Fig. 5.**
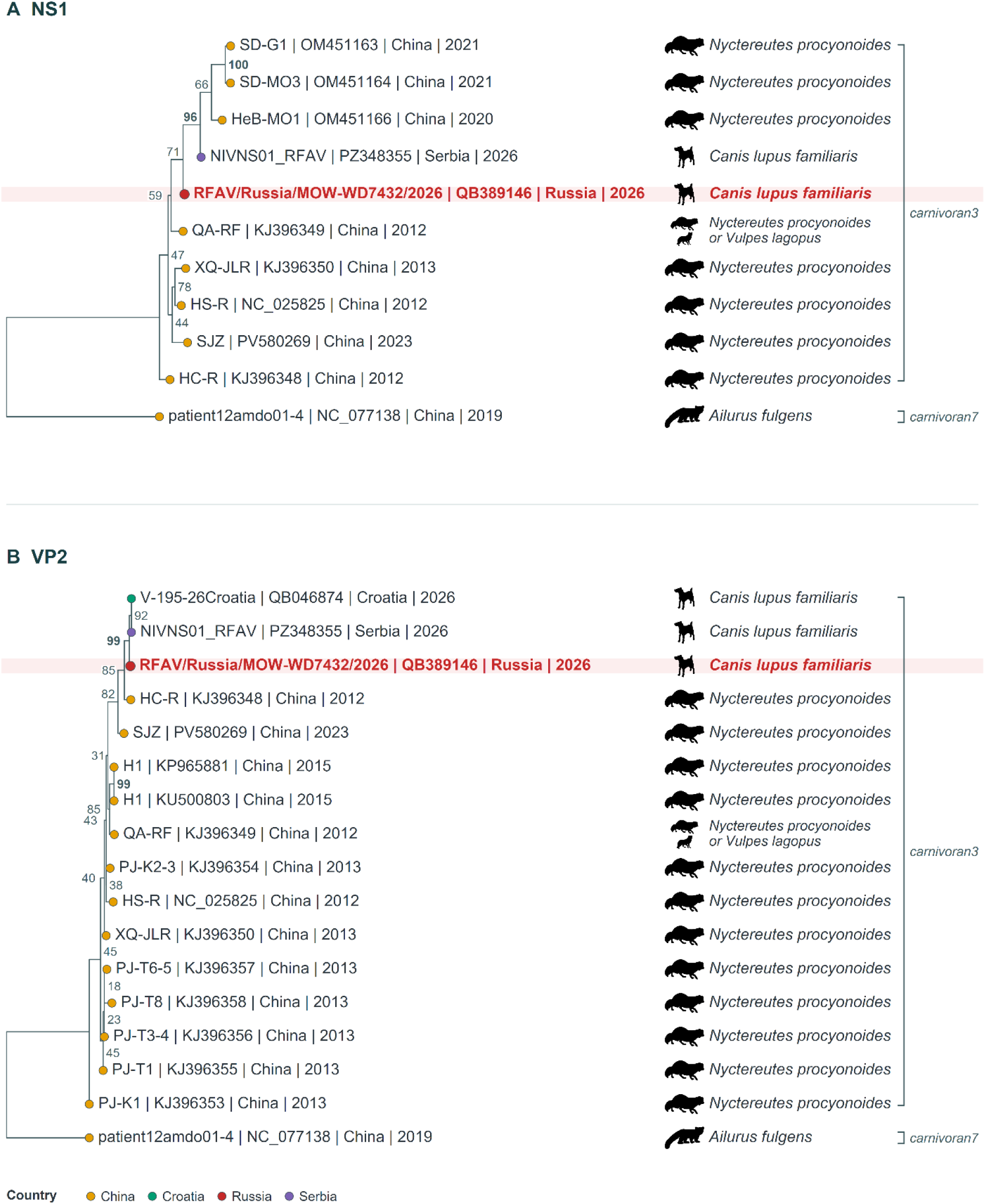
Maximum-likelihood phylogenetic trees based on the spliced nucleotide sequences of the NS1 (A) and VP2 (B) coding regions of amdoparvoviruses. Red panda amdoparvovirus (*Amdoparvovirus carnivoran7*) was used as the outgroup. The sequence generated in this study (RFAV/Russia/MOW-WD7432/2026) is highlighted in red.

The limited availability of sequence data precluded a reliable assessment of the temporal signal within Amdoparvovirus carnivoran3.

Haplotype network analysis was performed to explore potential transmission links among RFAV infections in domestic dogs. Minimum spanning network analysis of 16 partial VP2 nucleotide sequences of Amdoparvovirus carnivoran3 revealed 14 distinct haplotypes across 705 unambiguously aligned nucleotide positions (Fig. 6).

**Fig. 6.**
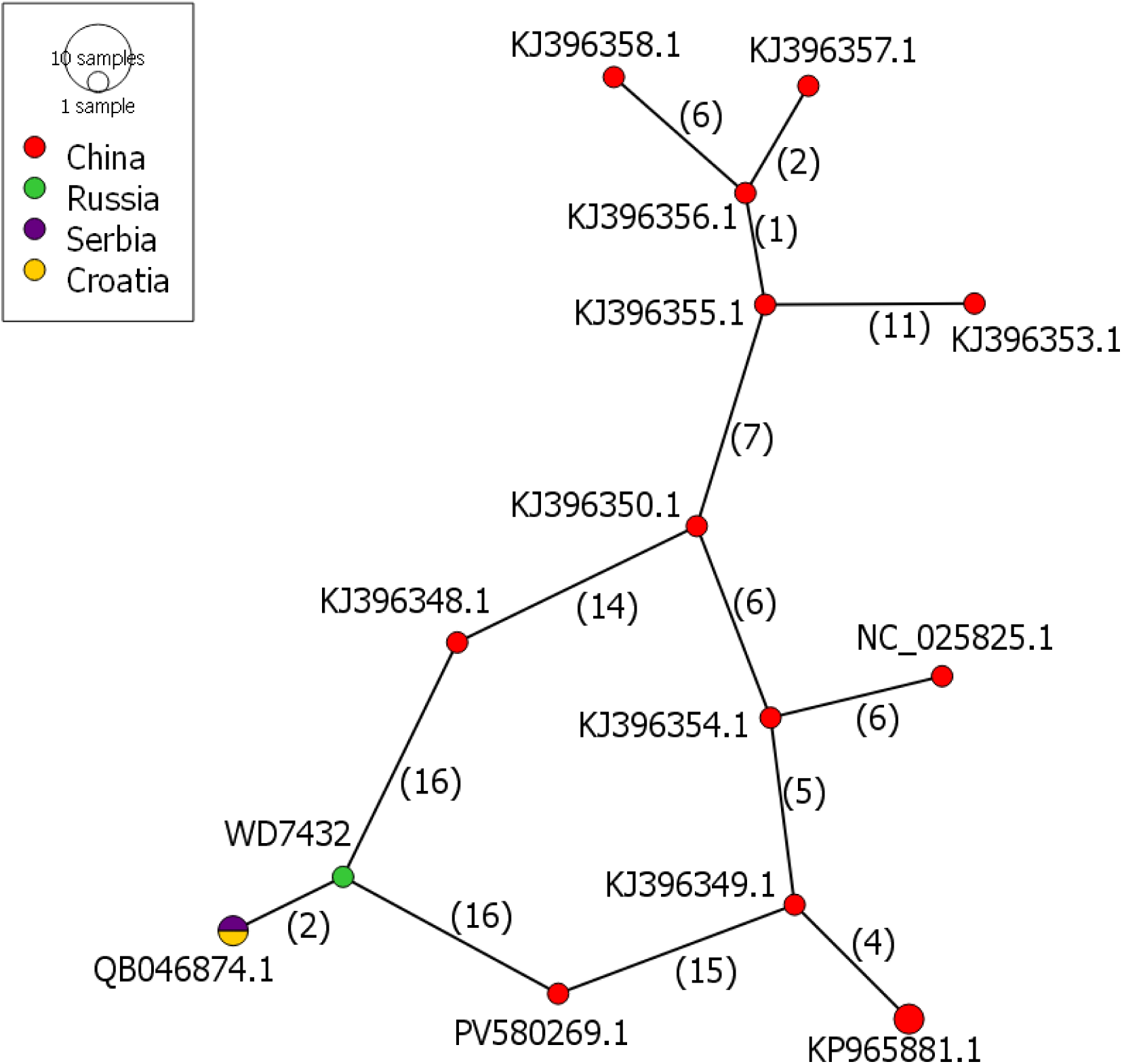
Minimum spanning haplotype network reconstructed using PopART based on partial VP2 nucleotide sequences (positions 2,754–3,525 relative to the RFAV reference genome, GenBank accession no. NC_025825.1). The number of nucleotide substitutions separating haplotypes is indicated in parentheses. The sequence generated in this study (RFAV/Russia/MOW-WD7432/2026) is highlighted in green.

The three RFAV sequences obtained from domestic dogs comprised two closely related haplotypes separated by only two nucleotide substitutions. The Serbian and Croatian sequences shared an identical haplotype, whereas the Russian sequence, RFAV/Russia/MOW-WD7432/2026, represented a distinct haplotype occupying an intermediate position in the network between the Serbian–Croatian haplotype and previously reported raccoon dog-associated viruses. The Russian haplotype differed from each of the two Chinese raccoon dog isolates, HC-R (KJ396348) and SJZ (PV580269), by 16 nucleotide substitutions, whereas the Serbian–Croatian haplotype differed from each of these isolates by 18 nucleotide substitutions.

No recombination events were detected in Amdoparvovirus carnivoran3 genomes using RDP software.

### Mutation analysis

We investigated whether strains of Amdoparvovirus carnivoran3 infecting domestic dogs exhibited distinctive features of genome organization or amino acid substitutions that distinguished them from other amdoparvoviruses.

The expression of amdoparvoviral genes involves alternative splicing mediated by conserved splice donor and acceptor sites. Nucleotide sequence logos were generated to assess the conservation and variability of these sites across members of the genus Amdoparvovirus. Six regions encompassing the NS1 donor, NS1–NS2 acceptor, NS2–NS3 donor, NS3 acceptor, VP1 donor, and VP1 acceptor sites were analyzed.

Comparative sequence analysis revealed that both domestic dog-associated RFAV strains, WD7432 and NIVNS01_RFAV, harbored nucleotide substitutions at the NS1 splice donor and NS3 splice acceptor sites, resulting in distinct sequence motifs that were absent from all other amdoparvovirus sequences included in the analysis (Fig. 7).

**Fig. 7.**
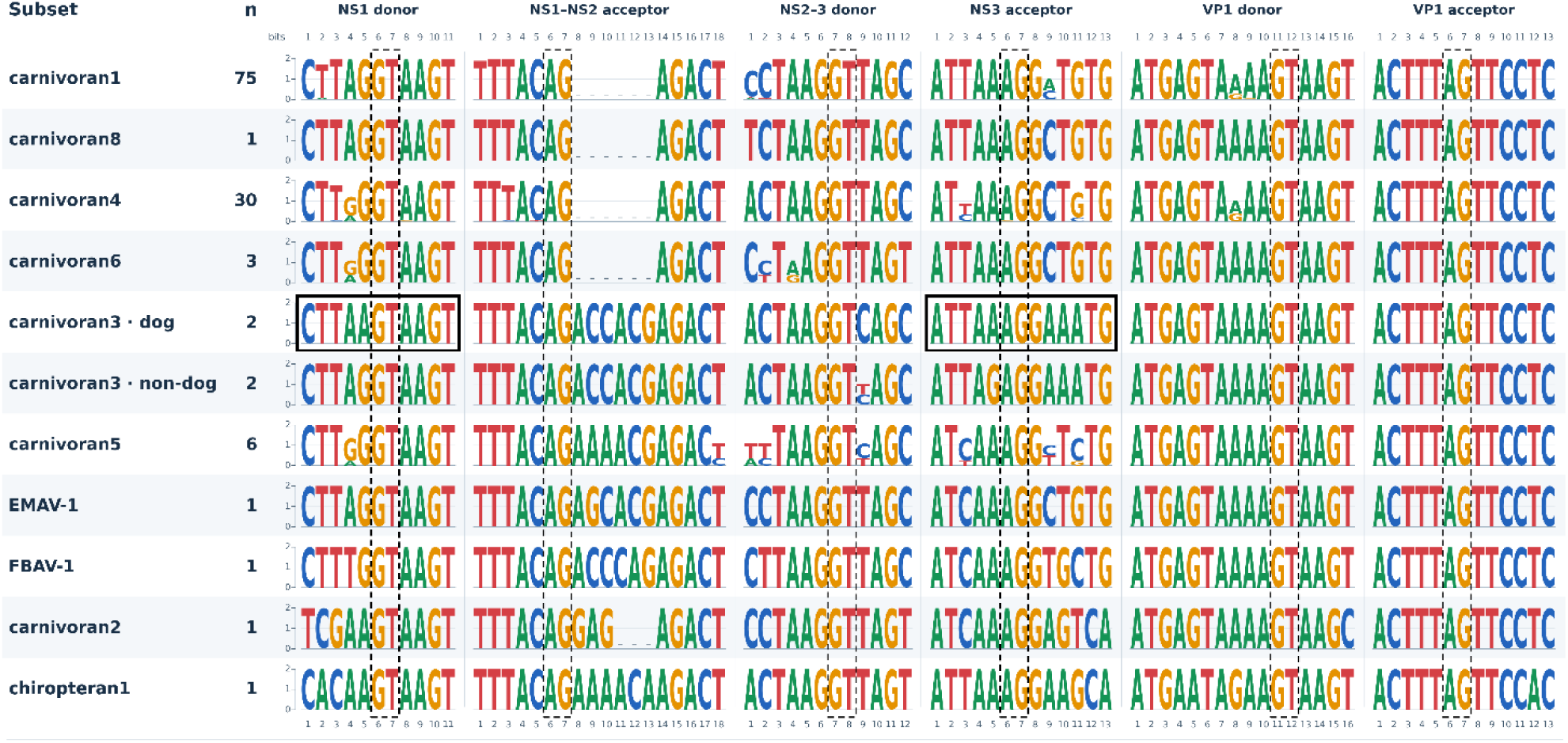
Nucleotide sequence logos of splice donor and acceptor sites in amdoparvovirus genomes. Distinctive sequence motifs identified in domestic dog-associated strains of Amdoparvovirus carnivoran3 are highlighted by solid black boxes. Dashed boxes indicate the 5ʹ and 3ʹ ends of introns, as defined by Canuti et al. (Canuti et al. 2022).

We further characterized the amino acid substitution profiles of RFAV strains of domestic dog origin across the viral ORFs.

The NS1 protein of both dog-associated RFAV strains harbored several amino acid substitutions that were absent from all other *Amdoparvovirus carnivoran3* sequences included in the analysis: V150L, S163N, D222N, S230N, S247G, T288N, P317Q, N520D, G571N/D, and E586K. However, these findings should be interpreted with caution, given that only two NS1 sequences of canine origin were available at the time of the analysis. Most functionally important motifs of the NS1 protein, including RCR II, Walker A, Walker B, Walker Bʹ, and Walker C, were conserved among RFAV strains. An exception was the RCR III motif, which harbored an S220G substitution in RFAV/Russia/MOW-WD7432/2026 (VIYLFGKNKI instead of VIYLFSKNKI). This substitution was absent from all other amdoparvovirus sequences included in the analysis.

Comparative analysis of the complete VP2 sequences of the Russian and Serbian strains and the partial VP2 sequence of the Croatian strain revealed three amino acid substitutions associated with RFAV strains of canine origin: Q/K225T, L267S, and K299T/A. Two of these substitutions were located within antigenic loops 2 (Q/K225T) and 3 (K299T/A). Length polymorphism was observed in the N-terminal polyglycine tract of the VP2 protein of RFAV/Russia/MOW-WD7432/2026. The predominant sequence variant (84,25%) in the Russian strain contained a polyglycine tract comprising 6 Gly residues, compared with 12 in the Serbian strain. The minor variant (15,40%) harbored an additional 3-aa deletion (GVG) at the C-terminal boundary of the polyglycine tract, reducing the number of consecutive glycine residues from six to five. The remaining 0.35% of reads exhibited alternative deletion patterns. However, this observation should be interpreted with caution given the potential for sequencing errors in repetitive nucleotide regions. The region implicated in antibody-dependent enhancement (ADE) of infection (amino acid residues 417–434) was largely conserved between dog-associated RFAV strains and other members of the species *Amdoparvovirus carnivoran3*.

## Discussion

With the exception of Aleutian mink disease virus (AMDV), which has considerable economic importance to the fur farming industry, amdoparvoviruses have long remained understudied. Their broad wildlife host range, encompassing ten species across four carnivoran families (*Mustelidae, Canidae, Mephitidae*, and *Ailuridae* (Alex et al. 2018, 2022)), as well as rodents (*Cricetidae* (Jackson et al. 2026)), shrews (*Soricidae* (Briggs et al. 2026)) and one species of Old World fruit bat (Kamani et al. 2022), underscores their considerable potential for cross-species transmission. The CPV-2 panzootic of the late 1970s illustrates the potential consequences of parvovirus host switching. Following its emergence in dogs, CPV-2 spread rapidly, infecting more than 80% of domestic and wild canids worldwide during 1978–1979 (Parrish and Kawaoka, 2005).

Recent reports of RFAV (*Amdoparvovirus carnivoran3*), previously associated primarily with raccoon dogs and foxes, in domestic dogs in Serbia (Gajdov et al. 2026) and Croatia (Ćorić et al. 2026), together with unverified social media reports of suspected RFAV infections in domestic dogs in several other European countries, including Finland, Norway, Poland, Bulgaria, Slovenia, and Italy (Lundahl 2026), have raised concerns regarding the emergence of a novel canine pathogen with panzootic potential. Of particular relevance, the first report from Serbia indicated that the affected dog had been imported from Russia in 2025.

The present study was undertaken to investigate suspected cases of RFAV infection in domestic dogs in Russia and to identify distinctive genetic features of dog-associated RFAV strains relative to other amdoparvoviruses. Following the initial molecular detection of RFAV, we developed a tiled amplicon-based sequencing assay that enabled the recovery of the first near-complete RFAV genome from the Russian Federation.

Among the key objectives of genomic epidemiology in the context of emerging viral infections are determining the timing and geographical origin of emergence, reconstructing evolutionary relationships, and inferring the directionality of transmission. Addressing these questions is particularly important for RFAV given its recent detection in domestic dogs across multiple countries and the potential role of international dog movement in its dissemination.

The Serbian and Croatian RFAV sequences were identical across the overlapping 772-nt region of the VP2 gene and clustered with the Russian sequence, forming a distinct dog-associated phylogenetic clade. Although these findings suggest a close evolutionary relationship among the three viruses, the limited genetic diversity, short sampling interval, and sparse geographical sampling preclude reliable inference of direct ancestry, transmission directionality, or the geographical origin of this lineage.

Cross-species transmission of parvoviruses may be accompanied by an increase in evolutionary rate. For example, the emergence of CPV-2 in dogs following a host switch from a feline-associated ancestral virus was associated with an approximately fourfold increase in the estimated evolutionary rate, from 0.578 × 10⁻⁴ substitutions/site/year for FPLV in cats to 2.181 × 10⁻⁴ substitutions/site/year for CPV-2 in dogs (López-Astacio et al. 2026).

Among amdoparvoviruses, evolutionary rate estimates are currently available only for AMDV (*Amdoparvovirus carnivoran1*), for which an evolutionary rate on the order of 10⁻⁴ substitutions/site/year was estimated based on partial NS1 sequences (Franzo et al. 2021). However, an earlier study with a smaller and geographically more restricted dataset failed to detect a significant temporal signal in AMDV (Knuuttila et al. 2009)

The limited availability of *Amdoparvovirus carnivoran3* sequences currently precludes a reliable assessment of temporal signal. In particular, the availability of only three RFAV sequences of domestic dog origin is insufficient to determine whether the emergence of RFAV in dogs was accompanied by a change in evolutionary rate. Furthermore, the prolonged duration of infection reported in RFAV-infected dogs to date (six months or longer) may further obscure temporal signal by introducing considerable uncertainty regarding the interval between infection and sampling. Additional genomic data spanning broader temporal, geographical, and host ranges are therefore required to elucidate the evolutionary dynamics of RFAV and assess potential changes in evolutionary rate associated with host switching.

Persistent viral infections may complicate molecular dating analyses by introducing heterogeneity in evolutionary rates and altering the relationship between genetic divergence and sampling time (Cortey et al. 2019). In the present study, the prolonged clinical course observed in the dog raises the possibility of an extended interval between RFAV acquisition and sample collection. Consequently, differences in the duration and dynamics of infection among individual animals may represent an additional source of uncertainty in the interpretation of temporal signal and molecular dating estimates. Longitudinal sampling would be required to establish the persistence and within-host evolutionary dynamics of RFAV in domestic dogs.

The intermediate position of the Russian RFAV haplotype in the minimum spanning network is compatible with the possibility that a similar haplotype circulated before RFAV was first detected in domestic dogs in Europe. Although haplotype network analysis provides a useful framework for exploring genetic relationships among closely related viral sequences, several limitations should be acknowledged. Minimum spanning networks are sensitive to sampling bias and may contain multiple equally parsimonious connections, complicating the interpretation of evolutionary relationships (Salipante and Hall 2011; Leigh and Bryant 2015). Furthermore, the intermediate position of a haplotype within an undirected network does not necessarily indicate its ancestral status or establish the direction of viral dissemination (Mavian et al. 2020; Sánchez-Pacheco et al. 2020). In the present study, the limited number of available RFAV sequences, their uneven geographical and temporal distribution, and the restriction of the analysis to a partial VP2 genomic region further constrain evolutionary inference. Discordant patterns of genetic clustering between NS1- and VP2-based haplotype networks have previously been reported for AMDV (Nituch et al. 2012). Direct ancestry, transmission direction and the geographical origin of dog-associated RFAV remain unresolved.

Alternative splicing represents an important mechanism regulating viral gene expression and has previously been implicated in viral host specificity and cellular tropism. In influenza A viruses, differential processing of viral pre-mRNAs and interactions with host splicing factors have been demonstrated to contribute to host range restriction and adaptation (Zhu et al. 2020; Bogdanow et al. 2019). The potential relevance of this mechanism to amdoparvoviruses is supported by their transcriptional organization, whereby multiple viral transcripts are generated through alternative processing of pre-mRNAs originating from a single promoter (Qiu et al. 2006). Choi et al., 2005 demonstrated that alternative splicing may contribute to cellular tropism in Minute Virus of Mice parvovirus (Choi et al. 2005).

In the present study, comparative analysis revealed nucleotide differences within splice-site-associated regions of domestic dog-derived RFAV sequences compared with those obtained from raccoon dogs. These observations raise the possibility that variation in viral RNA processing may be associated with host-dependent differences in gene expression. However, given the limited number of available dog-derived RFAV genomes and their close phylogenetic relationship, the observed substitutions may alternatively represent lineage-specific polymorphisms or a founder effect. Their functional significance and potential contribution to host adaptation remain to be established.

Comparative analysis of viral proteins revealed several amino acid substitutions associated with RFAV strains of domestic dog origin. Although multiple substitutions were identified in NS1, most functionally important motifs remained highly conserved. Of particular interest was the S220G substitution within the RCR III motif of the Russian strain, which was absent from all other amdoparvovirus sequences examined. The functional significance of this substitution remains unknown. Three amino acid substitutions (Q/K225T, L267S, and K299T/A) were associated with dog-derived RFAV strains in the VP2 protein, two of which mapped to antigenic loops 2 and 3. In contrast, the region implicated in antibody-dependent enhancement of infection was largely conserved across *Amdoparvovirus carnivoran3* sequences.

Collectively, these findings raise the possibility of host-associated genetic differentiation in RFAV. However, the limited number of available dog-derived sequences and their close phylogenetic relationship preclude distinguishing potential host-associated adaptations from lineage-specific polymorphisms or founder effects. The biological significance of these substitutions remains to be established.

Further genomic surveillance and molecular epizootiological studies of RFAV within the One Health framework are essential to elucidate its evolutionary dynamics, cross-species transmission and potential implications for domestic dogs.

## Authors’ contribution

AKo and SB planned the study. SB provided specimens and clinical data. NY designed oligonucleotides for whole-genome amplification and planned experiments. Aks, KK and AI performed PCR identification and whole-genome amplification. AIv and MK performed library preparation and next-generation sequencing, NY and AP performed data analysis. AKo coordinated the study and wrote the manuscript draft. DD revised the manuscript draft. All the authors revised and approved the final manuscript version

## Code or data availability

The dataset generated and analyzed during the current study is available in the GenBank repository (Acc. Number: QB389146). Scripts used in this study are available on GitHub (https://github.com/LMV-NIC-St-Petersburg/RFAV_study)

## Declarations

### Ethics approval

The authors confirm that ethical approval was not required, as all samples were obtained from routine diagnostic activity and no experimental procedures were performed.

### Consent to participate

Not applicable.

### Consent for publication

Written informed consent was obtained from the owner for the use of the animal’s clinical data, diagnostic samples, and images for research and publication purposes.

