## Supplementary Figure 1 for "First molecular detection and genetic characterization of RFAV (Amdoparvovirus carnivoran3) in a domestic dog in Russia"

### Supplementary Data

Supplementary Figure 1. Clinical appearance of Doberman Pinscher (animal ID: 3S)

(A) General appearance of the dog, (B) “Blue-eye” uveitis

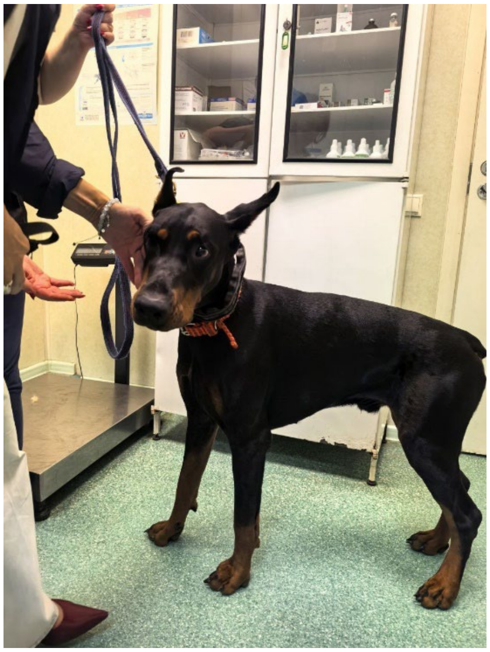

(A)

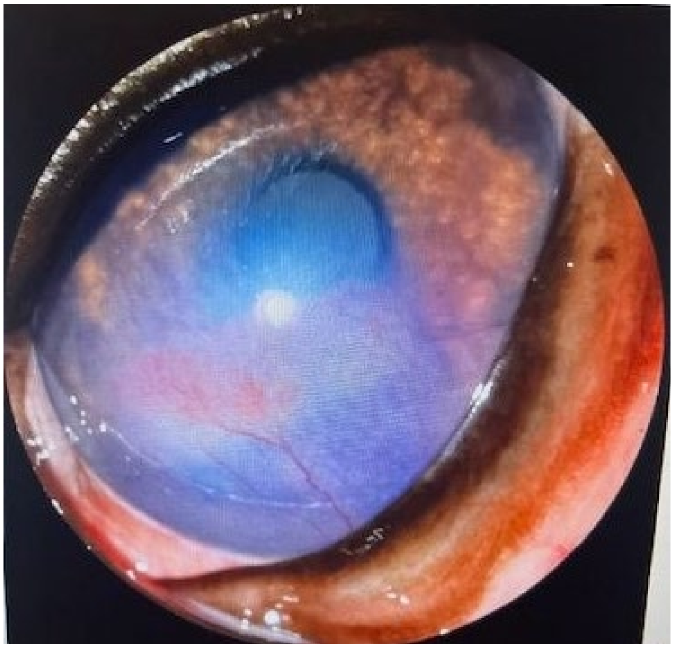

(B)
